# Mast seeding constrains the geographic ranges of perennial plants

**DOI:** 10.64898/2026.12.03.771074

**Authors:** Graydon J. Gillies, Nicole J. Kester, Mia N. Akbar, Megan Bontrager, Ryan D. Briscoe Runquist, Isaac Eckert, Hayden T. Fargo, María José Gómez Quijano, Ana Hernandez Martinez de la Riva, Heather M. Kharouba, Jalene M. LaMontagne, Carisa M. McGale, Jacob K. Moutouama, Carla A. Urquhart, Takuji Usui, Carissa D. Brown

## Abstract

Understanding how ecological and evolutionary dynamics shape species ranges is essential for anticipating responses to global change. Theory finds synchronous pulses of reproduction and dispersal can facilitate range expansion and the maintenance of larger range sizes, but this remains largely untested. Here, we use mast seeding data to investigate how temporal variation in dispersal shapes geographic distributions across 688 species of perennial plants. Contrary to predictions, higher interannual masting variability (CVp) is associated with smaller rather than larger range sizes. Furthermore, we found CVp increased across populations towards equatorward and poleward range limits but that high CVp did not promote climate tracking during contemporary range shifts. We suggest that high interannual dispersal variability may be a valuable strategy for persistence in sparse or stressed range-edge populations but might ultimately act to inhibit range sizes by exacerbating dispersal limitations or catalyzing metapopulation collapse.

**STATEMENT OF AUTHORSHIP:** GJG, MNA, & CDB conceptualized the initial ideas and acquired funding for the working group. All authors contributed to conceptualizing the data synthesis approach and study design. GJG and NJK led the analyses with support from MNA, RBR, MJGQ, JML, JKM, and TU. MNA visualized the phylogeny. GJG and NJK wrote the initial draft. All authors contributed to editing and approved of the final version of the manuscript.

**DATA ACCESSIBILITY STATEMENT:** Data and code are available at Zenodo: 10.5281/zenodo.24758572 (Gillies *et al*. 2026).

## 1 INTRODUCTION

Understanding the processes that shape species distributions is a fundamental goal of ecologists and evolutionary biologists (Freeman *et al*. 2018; Gaston 2009; Grinnell 1917; Sexton *et al*. 2009). An intuitive assumption is that dispersal, which we define here as the movement of individuals into or out of a population, plays an important role in shaping geographic ranges. Species with more potential for effective dispersal (e.g., greater dispersal distance or higher propagule production) should be able to access and persist in more patches of suitable habitat and more closely track shifts in climate. Greater dispersal distance and magnitude has also been hypothesized to facilitate niche expansion by allowing species to reach and adapt to a larger suite of environments, facilitating range expansion and the maintenance of larger range sizes (Hausharter *et al*. 2023; Slatyer *et al*. 2013). While range dynamics are certainly affected by spatial characteristics of dispersal and propagule traits, we often treat these factors as fixed over time. However, temporal variation in dispersal may play an important but comparatively underappreciated role for shaping species distributions (Peniston *et al*. 2019, 2023).

Theoretical work has shown that recurring high-magnitude pulses of dispersal could directly broaden species distributions through several ecological and evolutionary mechanisms (Peniston *et al*. 2019, 2023). First, infrequent pulses of dispersal into range-edge sink populations have been suggested to promote adaptation to harsh environments. Constant dispersal from the range core can overwhelm edge populations with maladaptive alleles that limit fitness (“gene swamping”). However, infrequent pulses of dispersal to sink populations can provide the necessary genetic material required for adaptation while limiting the maladaptive effects of gene swamping. Between these pulses of dispersal, sink populations at or beyond the range edge are free to undergo evolutionary rescue (Peniston *et al*. 2019). This increased adaptive capacity could be particularly important for overcoming niche-limitation at range edges where fitness falls below self-replacement (Hargreaves *et al*. 2014). Second, synchronous high-magnitude pulses of dispersal can allow range-edge populations to overcome Allee effects, characterized by positive density-dependent growth when population sizes are small (Stephens *et al*. 1999). Theoretical and empirical work suggest that Allee effects can strengthen towards and even maintain range limits and slow range expansions (Keitt *et al*. 2001; Tobin *et al*. 2007; Walter *et al*. 2017). Pulses of dispersal into beyond-range environments may allow populations to exceed the critical Allee threshold to undergo positive population growth. Together, these two mechanisms predict that species that exhibit greater temporal variation in dispersal, particularly synchronous high-magnitude pulses of dispersal, may undergo faster range expansion and maintain larger range sizes than species with more temporally uniform dispersal (Peniston *et al*. 2023).

In perennial plants, dispersal and reproduction are fundamentally linked life-history events, such that temporal variation in reproduction can be considered analogous to temporal variation in dispersal. Mast seeding, or masting, is a widespread and well-documented form of temporal variation in reproduction, defined as synchronous and highly variable interannual reproduction in perennial plants. Interannual variability in mast seeding (hereafter “masting variability”) is most often quantified as the coefficient of variation of annual reproductive effort (CVp = standard deviation/mean), where species with greater CVp exhibit greater variation in reproduction across years (Bogdziewicz *et al*. 2024; Kelly 1994; Silvertown 1980). Masting is generally understood to be adaptive for improving pollination efficiency and satiating seed predators to promote successful fertilization and recruitment (Kelly *et al*. 2001; Seget *et al*. 2022). Masting variability is a good measure of temporal variation in dispersal and recruitment from populations, as high-magnitude seed crops are associated with higher seed rain and proportionally higher seedling survival (Seget *et al*. 2022). Thus, masting in perennial plants represents an ideal system for testing how temporal variation in dispersal affects species range dynamics.

Mast seeding may have measurable effects on contemporary range shifts. However, such effects may be opposite at the leading (i.e., expanding) and trailing (i.e., retracting) edges of species ranges. If masting facilitates adaptation at leading range edges or allows populations to overcome range-limiting Allee effects, as indicated by theory (Peniston *et al*. 2019, 2023), high masting variability may allow species’ range shifts to more closely track climatic shifts (i.e., strong “climate tracking”). Conversely, at trailing range edges, high CVp may facilitate adaptation to novel climates and weaken climate tracking. In other words, species with low masting variability may exhibit trailing edge retractions that more closely track climate shifts, while species with high masting variability may instead persist or retract more slowly, weakening the relationship between climate shift velocities and range shift velocities.

Over longer, many-generation time scales, greater masting variability may facilitate adaptation and niche expansion or allow species to overcome range-limiting Allee effects, ultimately leading to larger range sizes compared to species with uniform dispersal across time. These effects may be especially important for elevational ranges that are more often constrained by niche limitations compared to latitudinal ranges (Hargreaves *et al*. 2014). However, synchronous pulses of dispersal are also hypothesized to reduce metapopulation persistence (Peniston *et al*. 2023), and it is possible that high masting variability can instead inhibit range expansions or limit range sizes where distributions are limited by habitat availability or geographic variation in metapopulation dynamics (Holt & Keitt 2000).

Masting behaviour may also vary among and within populations of a species due to variation in ecological and evolutionary processes throughout the range. For example, masting variability might increase towards geographic range limits via spatial sorting, whereby the most dispersive phenotypes become increasingly common or pronounced towards the leading edge of an expanding population (Miller *et al*. 2020; Phillips & Perkins 2019). Such signals of spatial sorting may also be stronger towards polar range limits than equatorial range limits due to recent post-glacial range expansions (Pielou 2008). There may also be natural selection for masting in range edge environments. For example, high masting variability might be especially important for ensuring successful pollination or satiating seed predators if abundance declines towards range limits (the “abundant centre” hypothesis; Brown 1984; Pironon *et al*. 2017). This strategy may be especially beneficial at equatorial range limits where seed predation intensity is thought to be greater (Hargreaves *et al*. 2024). Similarly, the “environmental stress hypothesis” suggests that stressful or resource-limited environments, which we expect to find at niche-limited range edges, can reduce the frequency of large seed crops thereby increasing masting variability compared to environments that are less stressful or nutrient rich (Fernández-Martínez *et al*. 2019). Although we expect that spatial sorting, abundance patterns, and environmental heterogeneity may produce consistent patterns of greater interannual masting variability near range edges, there are few tests of variation in temporal reproductive patterns across geographic distributions (but see Allen *et al*. 2012). Fortunately, time series of reproductive effort used to quantify masting variability have recently been compiled for hundreds of species, many represented by multiple replicate populations (Hacket-Pain *et al*. 2022). We aim to use these measurements of inter-population and inter-species variation in masting behaviour to understand how temporal variation in dispersal magnitude varies across geographic ranges and shapes the distributions of perennial plants.

Here, we use a phylogenetically-controlled data synthesis approach to (1) understand how masting variability affects range shift velocities and range sizes across 688 species of perennial plants and (2) investigate how population-level masting variability changes across geographic ranges.

We predict that:

1. Species with higher interannual masting variability (greater CVp) exhibit closer climate tracking at their leading range edges but weaker climate tracking (i.e., slower range contractions) at their trailing edges.

## 2. Species with greater CVp have larger range sizes

1. 3. Within species, masting variability (CVp) increases latitudinally towards geographic range limits, and the effect of range position on CVp differs towards equatorward vs. poleward range limits.

Contrary to expectations, we found higher masting variability is associated with smaller range sizes despite increasing towards both equatorward and poleward range limits. Furthermore, masting variability does not promote range expansion at leading edges or persistence at trailing edges. These results indicate pulsed reproduction and dispersal does not promote adaptation or overcome range-limiting Allee effects in a manner that facilitates range expansion but may be beneficial and thus selected for in sparse or stressed range edge populations. We suggest that masting might have the indirect consequence of exacerbating dispersal limitations or hindering metapopulation persistence at range edges to ultimately constrain geographic range sizes.

## 2 METHODS

### 2.1 Data synthesis

We synthesized data from multiple sources including MASTREE+ time series of reproductive effort to calculate species- and population-level estimates of masting variability (Hacket-Pain *et al*. 2022). We used range shift and climate shift data from BioShifts to assess how masting variability affects climate tracking (Comte *et al*. 2020; Lenoir *et al*. 2020), and Global Biodiversity Information Facility (GBIF) occurrence records to investigate how masting variability predicts range sizes and varies across latitudinal distributions. All data extraction and analyses were conducted with RStudio software (v. 2025.09.1+401; Posit team 2025) running in R (v. 4.5.1; R Core Team 2025).

We first acquired measures of masting variability using MASTREE+ by compiling time series of seed production, fruit/cone production, pollen production, and flower counts (Hacket-Pain *et al*. 2022). We filtered the MASTREE+ data for quantitative, continuous records with at least 10 years of observations to ensure temporal variation in reproductive effort could be adequately estimated (as in LaMontagne & Boutin 2009). For each time series, we calculated the coefficient of variation (CVp = standard deviation/mean) of annual reproductive effort to quantify masting variability, where larger values represent time series with greater deviations from the mean across time (i.e., greater temporal variation in reproduction; Buonaccorsi *et al*. 2003; Koenig 2021). For species-level analyses (predictions 1 and 2), we acquired a single measure of CVp for each species by calculating the median CVp across all time series of the selected metric. Where multiple traits were recorded for a single species, we used only one of the recorded metrics to calculate CVp, prioritizing metrics most directly related to fecundity and seed dispersal (in order: seed counts, fruit/cone counts, pollen counts, then flower counts) (see Supporting Information I and II for details).

To assess the relationship between CVp and climate tracking (prediction 1), we considered all 94 species represented in both the MASTREE+ and BioShifts databases from 35 genera across 17 families. Most species were members of Pinaceae (n = 34; 36.2%), followed by Fagaceae (n = 26; 27.7%) and Betulaceae (n = 8; 8.5%) (Fig. S2a). We define “climate tracking” as the ability of range shifts to track climate shifts (i.e., the relationship between range shift velocity and climate shift velocity among species). We used BioShifts data (Comte *et al*. 2020; Lenoir *et al*. 2020) to acquire range shift velocities (km/year) and associated climate velocities (defined as the velocity of the temperature shift at a given range edge; Supporting Information I). Range and climate shift velocities were obtained separately for leading and trailing range edges.

To assess the relationship between CVp and species range sizes (prediction 2), we considered all 688 species that were adequately represented in both the MASTREE+ data and GBIF (accessed Sept 24th, 2025; GBIF.org 2025). The families with the highest representation were Fabaceae (n = 54; 7.85%), Pinaceae (n = 49; 7.12%), and Fagaceae (n = 49; 7.12%) (Table S3). Using GBIF occurrence records, we calculated range size as (1) the alpha hull area, (2) the latitudinal range extent, and (3) the elevational range extent, taking precautions to exclude potentially erroneous or outlier occurrences (Supporting Information I). Alpha hull areas will closely estimate the total area occupied by a species but may not capture climate niche breadth since the relationship between geographic range size and climate niche area varies with latitudinal patterns in available land area (Dallas & Kramer 2022). Therefore, latitudinal ranges may better represent climatic niche breadth because climate gradients associate strongly with latitude.

To assess how population-level masting variability changes across geographic ranges (prediction 3), we used the subset of 55 species that were adequately represented by multiple populations (≥5) on MASTREE+. Again, most species were members of Pinaceae (n = 22; 40.0%), followed by Fagaceae (n = 18; 32.7%) and Betulaceae (n = 5; 9.1%) (Fig. S2). We calculated the distance of each MASTREE+ population from its species’ latitudinal median as a measure of latitudinal range position (i.e., the absolute difference between the latitude of the population and the median latitude of the species’ cleaned GBIF occurrence records). To standardize latitudinal range position between 0 and 1, we divided each population’s distance from its species’ median range latitude by the species’ latitudinal range extent. Finally, we classified each population into “poleward” or “equatorward” halves of the range using the population’s position relative to its species median range latitude, such that our populations were divided into subsets that could be used for core-poleward and core-equatorward regressions. No species had populations on both sides of the equator.

### 2.2 Analysis

To test prediction 1, that masting facilitates climate tracking at range edges (the slope of the relationship between range shift velocities and climate shift velocities [km/y]), we modeled range edge shift rates as a function of CVp, climate shift rate, and their interaction using Gaussian generalized linear mixed models (GLMMs) with the *pglmm* function in the phyr package (v. 1.1.3; Li *et al*. 2020) in separate models for each of our four edge types (leading latitudinal shifts, n = 44; leading elevational shifts, n = 44; trailing latitudinal shifts, n = 31; trailing elevational shifts, n = 23). A significant interaction would indicate that species climate tracking at a given range edge depends on CVp. We also included the absolute value of each species’ median latitude as a fixed predictor to account for potential latitudinal variation in shift velocities (Loarie *et al*. 2009). Lastly, we included the metric from which CVp was calculated (seed, cones, fruit, pollen, and flowers) as a random effect in these and all following models.

To test prediction 2, that greater masting variability is associated with larger range sizes, we fit the calculated alpha hull areas, latitudinal range extents, and elevational range extents to CVp in separate models using Gaussian GLMMs. As above, we also included median latitude as a predictor to account for latitudinal variation in range size (Stevens 1989) and the metric of reproduction (seed, cone, etc.) as a random effect. In our elevational range model, we also included median range elevation as a predictor to account for potential elevational variation in niche breadth and range size (Maccagni & Willi 2022). Due to poor residuals in these models, we conducted permutation tests for significance using 1000 runs of each model with the response variable randomized and recorded the proportion of randomized models with test statistics (Z scores) as large or larger than the test statistics produced from the model fit to the unrandomized data. We report these values as “*P* ≅” as exact values vary between randomizations.

To test prediction 3, that population-level masting variability increases towards species’ latitudinal range limits, we modelled CVp as a function of latitudinal range position, range edge type (equatorward vs poleward), and their interaction using a Gaussian GLMM. We also included the absolute value of the median range latitude as a fixed effect to account for latitudinal variation in CVp (Pearse *et al*. 2020). We used species as a random effect.

In all models, we incorporated a phylogenetic variance-covariance matrix in a proportional covariance structure to account for shared evolutionary history among species. We first acquired a phylogenetic mega-tree from Smith & Brown (2018) and pruned it to match each model’s list of species with the *get_tree* function in the rtrees package (v. 1.0.4; Li 2023), using matches to genus or family where species-level matches were unavailable. We then used the pruned trees to compute variance-covariance matrices using the *vcv* function in the ape package (v. 5.8–1; Paradis & Schliep 2019). We scaled all predictors and response variables with the *scale* function in base R prior to model fitting to allow comparison of regression coefficients.

## 3 RESULTS

### 3.1 Masting variability does not predict range shift velocities or climate tracking

Range shift velocities were not associated with the CVp of reproductive effort at any edge type (Fig. 1). Latitudinal range shift velocities at the leading edge ranged from –1.21 to 1.13 km/year (mean ± sd = –0.091 ± 0.38 km/year; n = 44) and at the trailing edge ranged from –7.46 km/year to 3.45 km/year (–0.18 ± 1.58 km/year; n = 31). Leading elevational velocities ranged from – 3.60 m/year to 12.88 m/year (1.9 ± 3.49 m/year; n = 44) and trailing elevational velocities from – 13.13 m/year to 6.06 m/year (–0.025 ± 3.24 m/year; n = 23).

**Figure 1.**
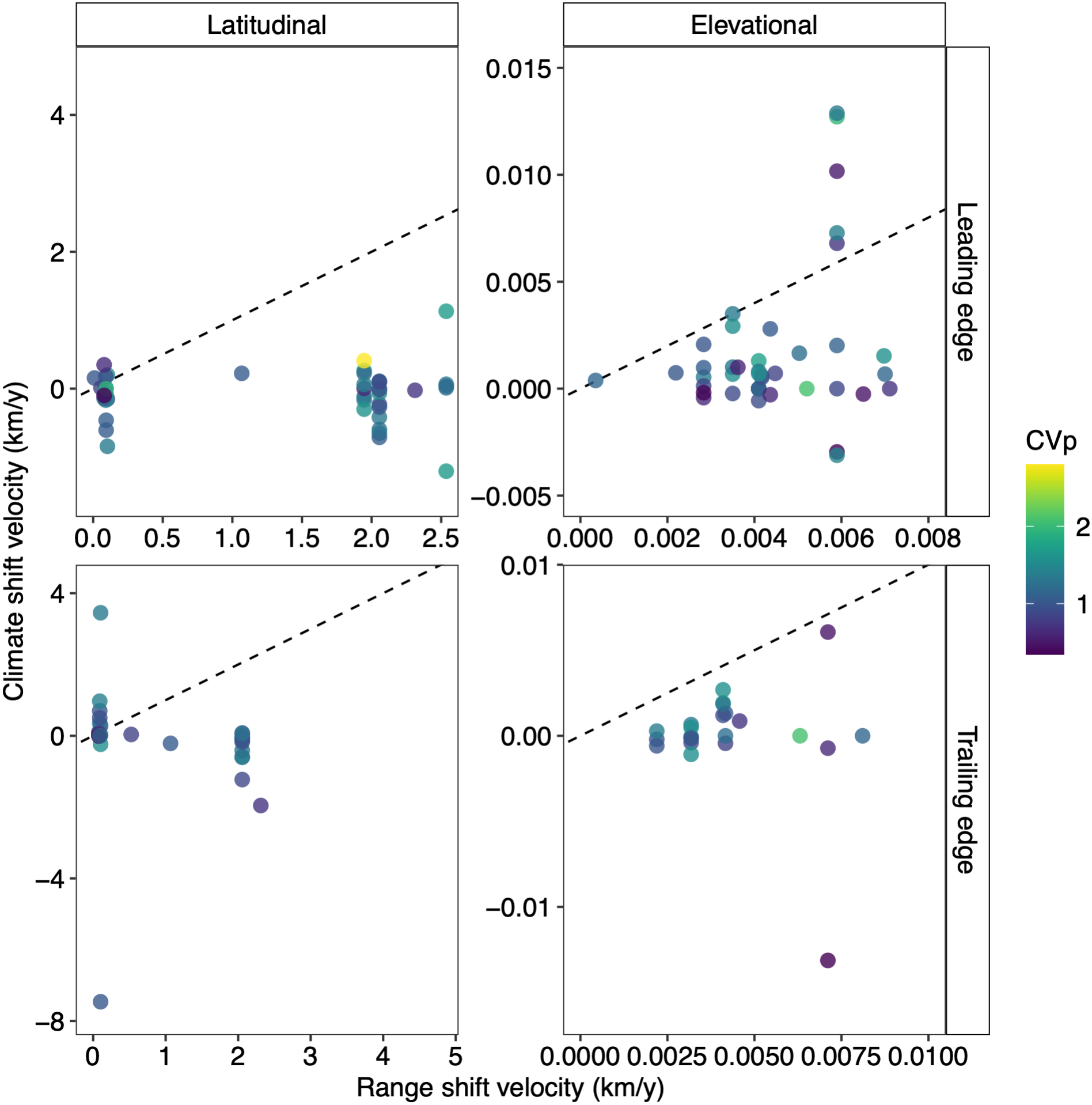
Range shifts do not track climate shifts at leading latitudinal edges (upper left), leading elevational edges (upper right), trailing latitudinal edges (lower left), or trailing elevational edges (lower right), and climate tracking is not affected by masting variability (CVp). Each point represents a unique species. Colours indicate the coefficient of variation (CVp = standard deviation/mean) of reproductive effort calculated from time series acquired from MASTREE+ (Hacket-Pain *et al*. 2022), ranging from low CVp (violet) to high CVp (yellow). The dashed 1-to-1 line represents perfect climate tracking: species that fall below this line are not expanding their ranges (top row) or contracting their ranges (bottom row) as fast as expected by climate shifts, while species above this line are shifting faster than expected.

For the species in these data, range shifts were not well-predicted by climate shifts, and differences in climate tracking (the slope of the relationship between range shift velocities and climate shift velocities) were not associated with CVp at any edge type (Fig. 1; Table 1). Summary statistics for model parameters are included in Table S1.

**Table 1.**
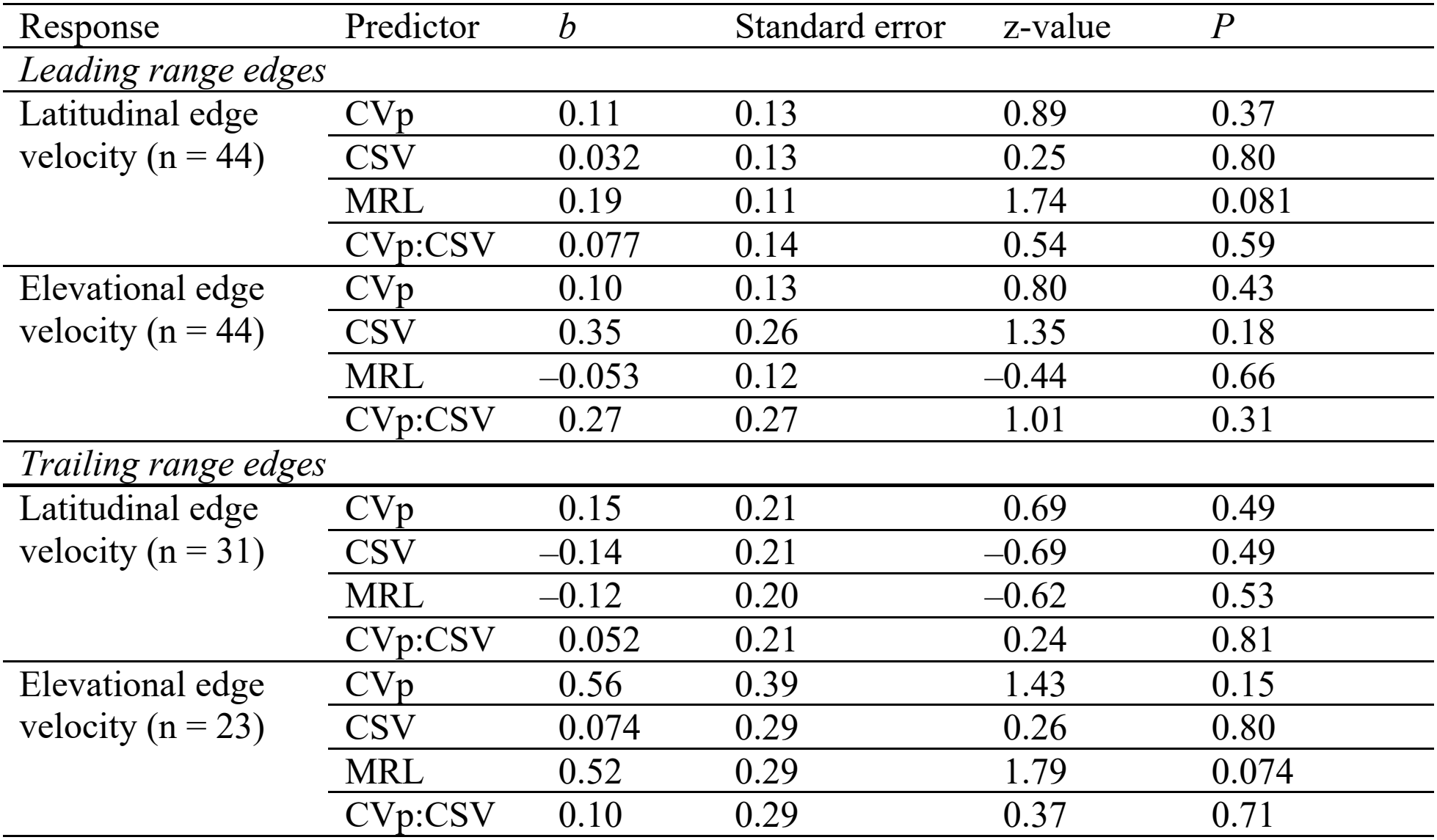
Gaussian GLM analyses of the effects of masting variability (CVp = standard deviation/mean), climatic isotherm shift velocities (CSV), and their interaction (CVp:CSV) on latitudinal and elevational range edge shift rates. Median range latitude (MRL) was included in all models to account for potential latitudinal gradients in shift rates. All response and predictor variables were scaled for comparison of regression coefficients.

### 3.2 Greater masting variability is associated with smaller range sizes

After accounting for phylogenetic relatedness and median latitude, permutation tests indicated that greater species-level estimates of CVp were associated with smaller range sizes regardless of how range size was measured. Alpha hull range sizes varied from 538.94 km^2^ (*Mosannona garwoodiae*) to 66.73 million km^2^ (*Betula pendula*) (mean ± sd = 4.65 ± 9.70 million km^2^), while latitudinal ranges varied from 0.073° (*M. garwoodiae*) to 99.29° (*Araucaria araucana*) (18.38 ± 15.48°) and elevational ranges varied from 0 m (for a handful of species with very few occurrences of equal elevation) to 6,584 m (*Shepherdia canadensis*) (1286 ± 704 m) (Table S2). CVp for species in the range size models ranged from 0.024 to 3.61 (1.17 ± 0.57) (Fig. S3).

Notably, the effect of CVp on range size was greatest for alpha hull areas (*b* = –0.12; *P* ≅ 0.001) and smaller for latitudinal ranges (*b* = –0.091; *P* ≅ 0.016) and elevational ranges (*b* = –0.070; *P* ≅ 0.042) (Fig. 2; Table 2). Alpha hulls also increased with latitude (*b* = 0.022; *P* ≅ 0), and elevational ranges increased with latitude (*b* = 0.0099; *P* ≅ 0) and elevation (*b* = 0.47; *P* ≅ 0). Latitudinal range sizes were not significantly associated with median range latitude (*b* = 0.000058, *P* ≅ 0.98) (Table 2).

**Figure 2.**
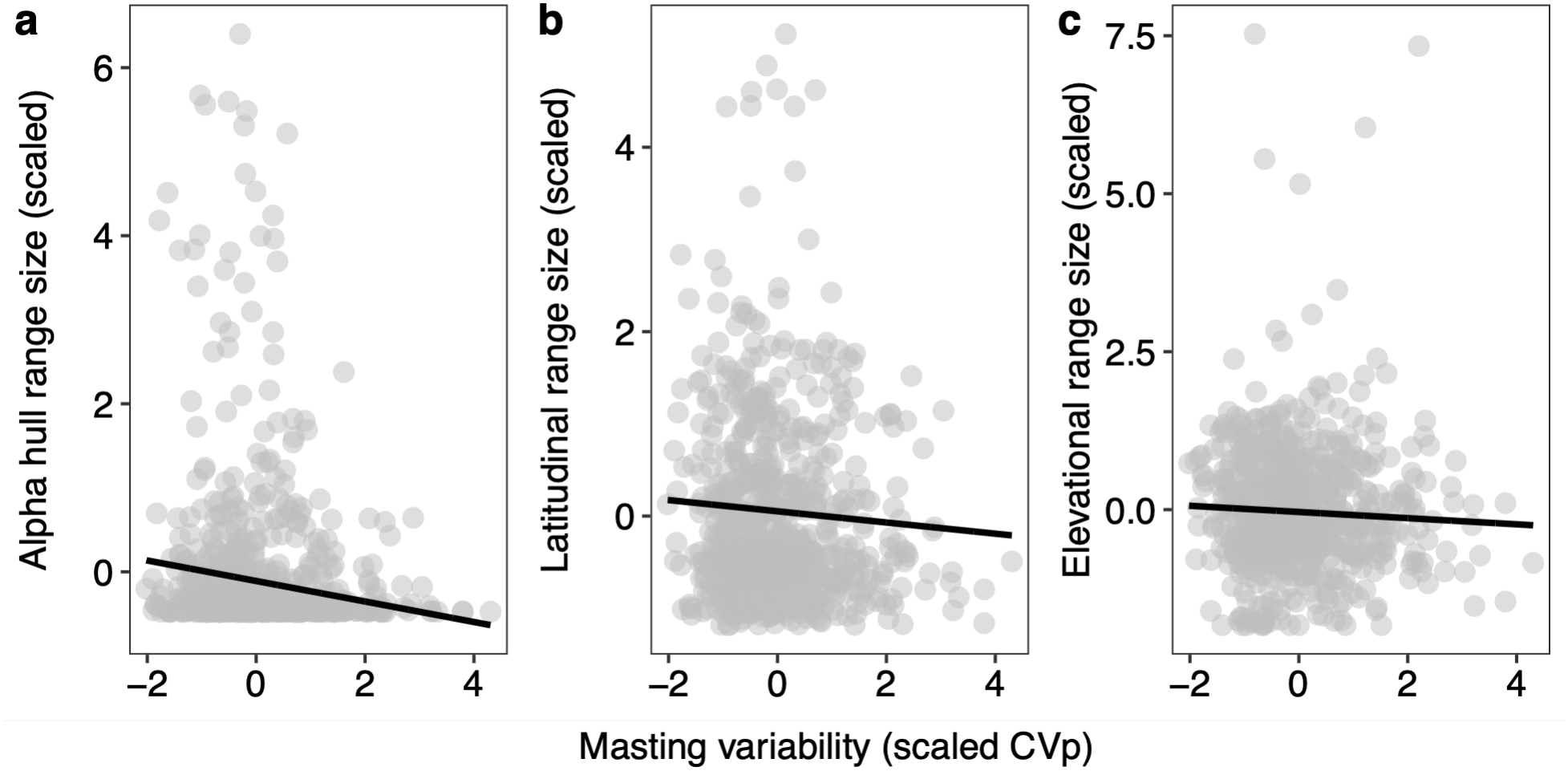
Species’ range sizes, measured from GBIF observations as (a) alpha hull areas, (b) latitudinal range extents, and (c) elevational range extents decline with masting variability (CVp = standard deviation/mean). Grey points are unique species. Model predictions are shown as solid black lines and significance was determined from permutation tests (Table 2). All variables are scaled.

**Table 2.** Gaussian GLM analyses of the effects of masting variability (CVp = standard deviation/mean) and median range latitude and elevation on measures of range size. All response and predictor variables were scaled and all models use a sample of n = 688 species. P-values were calculated from permutation tests and represent the proportion of 1000 randomized model runs with a parameter test statistic at least as large in magnitude as the test statistic acquired from the model fit to the original data. Significant predictors are bolded.

| Response | Predictor | *b* | *P* ≅ |
|---|---|---|---|
| Alpha hull area | **CVp** | –**0.12** | **0.001** |
|  | **Median range latitude** | 0.022 | **0** |
| Latitudinal range (97.5<sup>th</sup> percentile – 2.5<sup>th</sup> percentile) | **CVp** | **–0.091** | **0.016** |
|  | Median range latitude | 0.000058 | 0.983 |
| Elevational range (97.5<sup>th</sup> percentile – 2.5<sup>th</sup> percentile) | **CVp** | **–0.070** | **0.042** |
|  | **Median range latitude** | **0.0099** | **0** |
|  | **Median range elevation** | **0.47** | **0** |

### 3.3 Masting variability increases towards range limits

CVp increased significantly towards latitudinal range limits (*b* = 0.10; *P* = 0.0007) across the 55 species included in our range-position models, and was on average higher in equatorial populations compared to polar populations (*b* = 0.11; *P* = 0.0003) (Fig. 3; Table 3). CVp was not significantly predicted by species latitudinal median or the interaction between edge type (poleward or equatorward) and range position.

**Figure 3.**
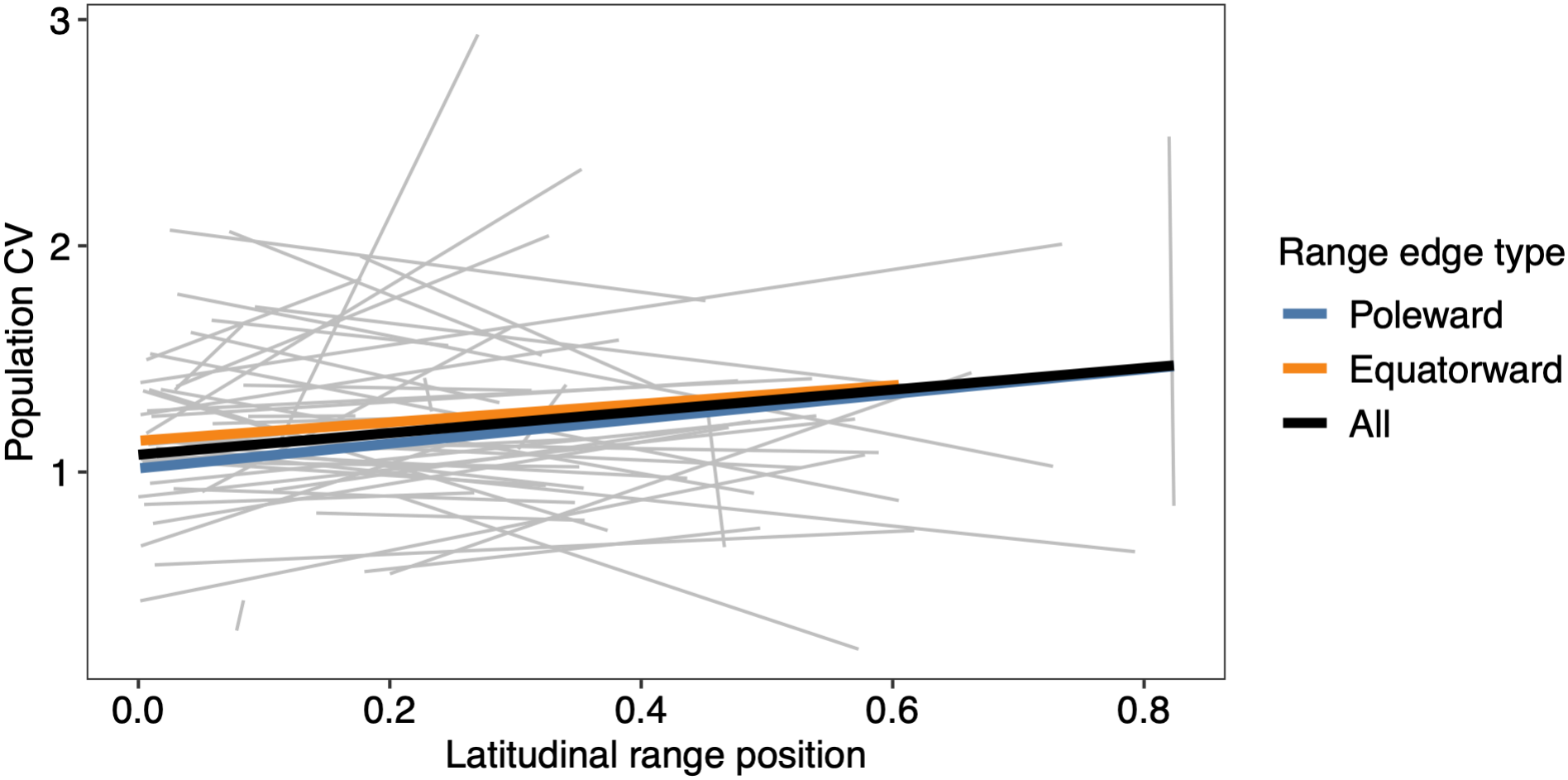
Across populations, masting variability (CVp = standard deviation/mean) increases towards geographic range limits. The slope of this pattern is not significantly different towards equatorward (orange) vs poleward (blue) limits, though equatorial populations have significantly higher CVp values than poleward populations. Latitudinal range position is a standardized distance to species latitudinal range limits: 0 is the range core (median latitude of GBIF occurrence records for each species) and 1 is the range edge (2.5th or 97.5th percentile of latitudes for equatorial and polar edges, respectively). Grey lines represent model estimates for unique species (n = 55). Population time series ranged from 10 to 69 years (mean ± sd = 22.33 ± 15.67 years).

**Table 3.** Gaussian GLM analyses of the effects of latitudinal range position (distance to the median latitude of the species’ range) and range edge type (poleward vs equatorward) on interannual reproductive variability (CVp = standard deviation/mean). The positive coefficient for range edge type indicates CVp is larger in equatorward (relative to the median range latitude) populations, and the positive interaction parameter indicates a larger effect of range position on CVp in poleward populations. All response and predictor variables were scaled for comparison of regression coefficients. Significant predictors are bolded.

| Predictor | *b* | Standard error | *z*-value | *P* |
|---|---|---|---|---|
| **Latitudinal range position** | **0.10** | **0.03** | **3.37** | **0.0007** |
| **Range edge type** | **0.11** | **0.03** | **3.63** | **0.0003** |
| Latitudinal range position: Range edge type | 0.01 | 0.03 | 0.48 | 0.63 |
| Species median latitude | –0.18 | 0.11 | –1.55 | 0.12 |

## 4 DISCUSSION

Although theory suggests that synchronous pulses of reproduction and dispersal facilitate range expansion and the maintenance of larger ranges, empirical tests of this prediction are lacking. Using a phylogenetically-controlled data synthesis approach, we found evidence that interannual variability in reproduction influences species range dynamics, although not always in line with our predictions drawn from theory. Specifically, we did not find evidence that masting variability affects climate tracking (Fig. 1). However, it remains possible that the time scale of climate change is too rapid relative to the generation times of perennial plants for pulsed propagule production to meaningfully affect climate tracking, and that geographic range sizes may better capture the effects of pulsed dispersal of propagules on range expansion over longer timescales. Yet, contrary to expectations, our results suggest that pulsed dispersal may act to constrain rather than broaden geographic ranges (Fig. 2). Furthermore, we found that CVp generally increases towards latitudinal range limits (Fig. 3). Taken together, this suggests that masting might be favourable or selected for in certain range edge environments but ultimately inhibits range sizes.

### 4.1 Masting in range-edge environments

We found interannual variability in reproduction (CVp) increased towards equatorward and poleward range limits (Fig. 3). We predicted that we would observe higher masting variability towards geographic range limits via spatial sorting, whereby the most dispersive phenotypes become increasingly common or pronounced towards the leading edge of an expanding population (Miller *et al*. 2020; Phillips & Perkins 2019). However, our findings that CVp is not associated with closer climate tracking or larger range sizes suggest that higher masting variability does not enable colonization or range expansion like we would expect with spatial sorting. Rather, increasing CVp towards geographic range limits is likely either a plastic response or a result of selection imposed by features of range-edge environments. Interestingly, this result is contrary to findings that CVp declined towards the equator and poles and was highest at mid-latitudes (Pearse *et al*. 2020; though importantly, our approach is concerned with latitudinal distances to range edges rather than absolute latitude, and we used a higher threshold for minimum time series length to filter populations included for CVp calculations).

There are several reasons we suggest masting variability may be a particularly effective strategy, and therefore more common, in range-edge environments: First, synchronous pulsed reproduction at range edges may effectively overcome mate limitations. Towards range limits, many species have lower population sizes, density, and/or habitat occupancy (the “abundant centre” hypothesis; Pironon *et al*. 2017). At these sparse range-edge populations, synchronous pulsed reproduction should increase the likelihood of successful pollination when potential mates are farther apart or more difficult to reach, and the increased pollination efficiency associated with large synchronous reproductive events has been proposed as an ultimate mechanism for the evolution of mast seeding (Kelly 1994). While evidence for the importance of pollen-limitation at range edges is mixed (Dawson-Glass & Hargreaves 2022), some empirical work has reported pollen limitation in poleward and high-elevation populations of woody species including *Betula spp.*, *Picea spp.*, and *Larix laricina* (Elliott 1979; Holm 1994; Sirois 2000; Weis & Hermanutz 1993) as well as at the range limits of some herbaceous perennials (Davis *et al*. 2004; Sánchez-Castro *et al*. 2022). It is possible that higher interannual masting variability is a strategy for overcoming mate limitations at range edges (similar to selection for selfing at range edges; Hargreaves & Eckert 2014).

An alternative but not mutually exclusive hypothesis is that the intensity of seed predation increases towards, and may contribute to the maintenance of, geographic range limits, favouring pulsed seed production for predator satiation. Despite general expectations that seed predation is more intense and implied to be more likely to control range limits at lower latitudes (Hargreaves *et al*. 2019, 2024; but see Moles & Westoby 2003), we did not detect a difference in the effect of range position on CVp in equatorward range edges compared to poleward range edges. One explanation is that seed predation remains an important selective pressure at cold range limits (Brown & Vellend 2014; Cairns *et al*. 2007). For example, a recent study found pre-dispersal insect granivory was widespread at northern spruce treelines in a non-mast year and, surprisingly, was most intense in lower-density stands (Brehaut *et al*. 2022). Similarly, a seeding experiment across an upper elevational limit found beyond-range regeneration of sugar maple (*Acer saccharum*) was almost entirely prevented unless seed predators were experimentally excluded (Brown & Vellend 2014). In light of our finding of increased CVp at range limits, studies focused on seed predation dynamics in mast vs. non-mast years at range edges and on the relative importance of seed predation at warm vs. cold range limits may prove fruitful.

Furthermore, while our results do not preclude the possibility that increasing CVp towards range limits is a plastic response to resource limitation or stress (per the environmental stress hypothesis), another synthesis found no strong effect of climatic marginality on CVp (Foest *et al*. 2025). Moreover, many range edges do not coincide with declining habitat quality (Hargreaves *et al*. 2014; Lee-Yaw *et al*. 2016). Thus, our results may represent some effect of range position beyond the effects of declining habitat quality or changing climatic conditions.

### 4.2 Masting variability constrains range sizes

Contrary to expectations, greater CVp was associated with smaller rather than larger range sizes regardless of how range size was measured, suggesting that temporal variability in propagule production might ultimately act to inhibit rather than facilitate range expansion over long (many-generation) time scales. Our range-position results suggest that greater masting variability might be advantageous in range edge habitats where selective pressures like seed predation or mate limitation are stronger. However, when adaptive for seed predator satiation, masting is generally expected to be most efficient if most seed lands in a small area to satiate post-dispersal seed predators. Drawing on this idea, Davies et al. (2025) hypothesized that selection for masting may coincide with selection for lower dispersal distance. At range edges, selection for high interannual reproductive variability might intensify selection for shorter dispersal distances (Hargreaves & Eckert 2014), exacerbating dispersal limitations at range edges and limiting range sizes. However, empirical data on interpopulation geographic variation in dispersal distance is rare (Hargreaves & Eckert 2014), and we are not aware of any tests of how dispersal distances and measures of masting co-vary towards geographic range limits.

Our finding that greater CVp is associated with smaller range sizes may also suggest that, while masting is possibly important for persistence at range edges, masting does not provide the adaptive benefits that facilitate niche expansion as we anticipated. This may be in part because of differences in the time between mast seeding events compared to the time between pulsed dispersal events described in theory (Peniston *et al*. 2019). Generally, mast seeding events have a return interval shorter than one generation (Kondrat *et al*. 2025; LaMontagne & Boutin 2009). However, theoretical models show adaptive benefits for sink populations when pulses of immigration are interspersed between several generations, rather than within a single generation, to allow sink populations to undergo evolutionary rescue without gene swamping (Peniston *et al*. 2019). Thus, adaptation to harsh sink environments as envisioned by Peniston et al. (2019) may only be relevant for short-lived perennials that produce multiple generations between mast-seeding events, and these species are under-represented in the MASTREE+ data (Table S2, Fig. S3). Furthermore, a recent review found little support for gene swamping as a mechanism maintaining geographic range limits, and that genetic impoverishment of range edge populations is more common (Kottler *et al*. 2021). Therefore, while infrequent pulses of dispersal could allow sink populations at range edges to undergo evolutionary rescue without gene swamping from the range core (Peniston *et al*. 2019), periods without immigration to range edge populations may instead simply be more detrimental than constant dispersal and high gene flow.

An important, related caveat is that high magnitudes of reproduction do not necessarily translate to large pulses of recruitment if seed viability is low at range edges. Several studies have reported diverging climatic predictors of seed fall and seed viability towards range edges (Brown *et al*. 2019; Roland *et al*. 2014), and measures of masting variability in MASTREE+ may not yield the hypothesized adaptive benefits if high reproductive variability is associated with low seed viability, germination, and recruitment. For some species, environmental stress at range edges may induce both high reproductive variability (by increasing the return interval of mast seeding events; Foest *et al*. 2025) and low seed viability.

Outside the context of species distributions, theory also suggests that pulsed dispersal could contribute to metapopulation collapse, which may limit persistence in patchy range-edge environments. Pulsed patch colonization causes large fluctuations in patch occupancy and lower long-term mean patch occupancy, consequently increasing the likelihood of metapopulation collapse (Peniston *et al*. 2023). Though seldom tested, there is empirical support for the role of declining habitat availability and unfavourable shifts in metapopulation dynamics towards species range limits (Gillies *et al*. 2025), and many species exhibit declines in patch occupancy that are expected to arise from geographic variation in metapopulation dynamics (Pironon *et al*. 2017). For species that encounter increasingly patchy habitat towards range limits, theory predicts pulsed dispersal may prevent persistence in these range-edge landscapes (Peniston *et al*. 2023) and ultimately limit range sizes. Experimental approaches or long-term observational studies of population dynamics may be necessary for investigating the consequences of temporal dispersal variability on landscape persistence.

### 4.3 Implications for species distributions

Masting behaviour may be changing in response to global warming, but the direction of these changes is not consistent (Hacket-Pain & Bogdziewicz 2021; Journé *et al*. 2025). One study found masting variability has increased over the past century, particularly for species that already tend to exhibit mast seeding behaviour (Pearse *et al*. 2017). Other studies have found conflicting patterns: for example, in European beech, interannual reproductive variability and population synchrony declined over a 39 year period (Bogdziewicz *et al*. 2020), while there was no change in interannual variability in reproduction in four genera of North American Pinaceae over 55 years (LaMontagne *et al*. 2021). The occurrence of shifts in reproductive patterns may impose novel challenges on species that depend on masting for recruitment, particularly in range-edge environments.

We have shown temporal variability in dispersal may be an important strategy for persistence at range edges but may also constrain range sizes. Thus, changes in masting behaviour due to climate change may pose serious threats to the long-term persistence of species that employ this reproductive strategy. Species with smaller range sizes experience demonstrably larger extinction risk (Chichorro *et al*. 2019), and we have shown species that exhibit high masting variability have smaller ranges but do not necessarily track climate shifts better, which may put them particularly at risk under global change. Populations at range edges, where pollen limitation or seed predation may be more intense, might be especially vulnerable if climate change modifies or hampers mast-seeding strategies. Our findings raise questions about the mechanisms that might account for inter-population geographic variation in mast seeding patterns and how this reproductive variability consequently limits range sizes. Understanding the mechanistic drivers of these patterns will be essential for understanding how temporal dispersal variability affects how species respond to global change.

## ACKNOWLEDGEMENTS

We thank the Canadian Institute of Ecology and Evolution (CIEE) for funding the working group that developed this project; the Natural Sciences and Engineering Research Council of Canada (NSERC) for graduate scholarships to GJG, NJK, MNA, IE, CMM, and CAU; NSERC for Discovery Grants to MB and CDB; and the University of Toronto FAS & EEB Postdoctoral Fellowships to MJGQ and TU. JML was supported by the E. Desmond Lee Endowed Professorship at the University of Missouri-St. Louis.

