## Supporting Information for "Mast seeding constrains the geographic ranges of perennial plants"

TITLE

SUPPORTING INFORMATION I

Supplementary methods

*S3.1 MASTREE+ Data*

After acquiring the MASTREE+ data, we first standardized species’ names with the *name_backbone* function in the rgbif package (v. 3.8.3; Chamberlain *et al.* 2025) in RStudio software (v. 2025.09.1+401; Posit team 2025) running in R (v. 4.5.1; R Core Team 2025). Coefficients of variation (CVp) were positively correlated across traits where multiple traits were measured within a population (*r* = +0.63 for seeds and flowers, r = +0.42 for fruits and flowers; Supporting Information II), supporting our compilation of multiple traits for quantifying interannual reproductive variability.

*S3.2 BioShifts Data*

BioShifts is a global dataset that compiles reported range shift velocities at leading edges, trailing edges, and range centroids across both latitudinal and elevational gradients around the globe (though with a bias towards the northern hemisphere; Lenoir *et al.* 2020). At the location of each range shift, the authors calculated climate shift velocities (i.e., the “local velocity of temperature change”; km/yr) using local climate data and the spatial extent of each case study (see Lenoir *et al.* 2020 for details). Where species were represented by multiple range shift estimates, we calculated the median range shift velocity and isotherm shift velocity.

The 94 species represented in both the MASTREE+ and BioShifts data are from 35 genera across 17 families. Most species were members of Pinaceae (n = 34; 36.2%), followed by Fagaceae (n = 26; 27.7%) and Betulaceae (n = 8; 8.5%) and populations used to calculate species-level CVp values were distributed across Europe (n = 441), North America (n = 277), Africa (n = 3), and Oceania (n = 2). These data represent 1670 unique time series, including 1010 time series of seed counts, 398 of fruit counts, 187 of cone counts, 66 flower counts, and 9 of pollen counts. Time series ranged from 10 to 69 years (mean ± sd = 20.60 ± 13.20 years) from 1874 to 2022. For these 94 species, we filtered leading latitudinal shift velocities, leading elevational shift velocities, trailing latitudinal shift velocities, trailing elevational shift velocities, and each of their respective isotherm shift velocities for inclusion in separate models.

*S3.3 GBIF Data and Range Size Metrics*

To calculate measures of species’ geographic range sizes, we first downloaded occurrence data from GBIF (accessed Sept 24th, 2025; GBIF.org 2025) using the *occ_download* function in the rgbif package (v. 3.8.3; Chamberlain *et al.* 2025) for each species found in the filtered MASTREE+ data. We cleaned occurrence records using tools in the CoordinateCleaner package (v. 3.0.1; Zizka *et al.* 2019) (e.g., using the outlier removal function and removing likely erroneous coordinates, duplicate records, coordinates with low precision, or those within close proximity to biodiversity institutions, country centroids, and country capitals), then thinned the occurrence records to one per 10-km by 10-km grid cell to minimize sampling bias.

We then calculated three measures of range size for each species: first, we calculated the alpha hull area using the *getDynamicAlphaHull* function in the rangeBuilder package (v. 2.2; Davis Rabosky *et al.* 2016) using the default settings and clipping along coastlines to only include terrestrial areas. Alpha hulls are generally more appropriate for calculating species’ ranges than convex hulls, as they allow for explicit inclusion of discontinuities in species’ distributions and are generally less prone to sampling bias (Burgman & Fox 2003). Second, we calculated latitudinal range extents for each species as the difference between the 97.5^th^ and 2.5^th^ percentiles of latitude to avoid undue influence of potentially erroneous high- or low-latitude occurrences in GBIF. Lastly, we used elevation data associated with the filtered GBIF records to calculate elevational range extents as the difference between the 97.5^th^ and 2.5^th^ percentiles of elevation. For species that did not have elevation data associated with GBIF records, we supplemented by acquiring elevation data from coordinates using tools in the elevatr package (v. 0.99.1; Hollister *et al.* 2025). Our range size data, which we derived from species present in both the MASTREE+ data and GBIF, included 688 species representing 385 genera across 113 families, with populations used to calculate species-level CVp values from the Americas (n = 627), Europe (n = 457), Africa (n = 240), Asia (n = 138), and Oceania (n = 58).

For the objective of examining interpopulation signals of masting variability across species’ geographic ranges, we further filtered the MASTREE+ dataset to retain only species with at least five populations within a single continent to prevent intercontinental climate variation from masking latitudinal patterns. This resulted in 55 species-continent pairs reflecting 55 species total (i.e., no species had time series across at least five populations on multiple continents). The 55 species remaining reflected 17 genera across 11 families distributed across North America (n = 31), Europe (n = 16), Asia (n = 4), Oceania (n = 2), and South America (n = 2). Once again, most species were members of Pinaceae (n = 22; 40.0%), followed by Fagaceae (n = 18; 32.7%) and Betulaceae (n = 5; 9.1%). These data included 1098 populations, comprising 587 populations measuring seed counts, 316 measuring cone counts, 138 measuring fruit counts, 39 measuring pollen counts, and 18 measuring flower counts. Population time series ranged from 10 to 69 years (mean ± sd = 22.33 ± 15.67 years). CVp values ranged from 0.14 to 3.75 (1.18 ± 0.52).

SUPPORTING INFORMATION II

Correlations of coefficients of variation across traits

We calculated Pearson’s correlation coefficients (*r*) between the coefficients of variation (CVp) for all populations in MASTREE+ where multiple traits were measured (e.g., both seed counts and flower counts). Across all populations with time series ≥ 10 years, only two trait combinations were measured at single populations: flower and seed counts (n = 26) and flower and fruit counts (n = 30). We used the *cor* function in base R to calculate correlation coefficients between the coefficients of variation for both trait combinations. The coefficients of variation were positively correlated for both seed and flower counts (*r* = 0.62; Fig. S1a) and fruit and flower counts (*r* = 0.42; Fig. S1b).

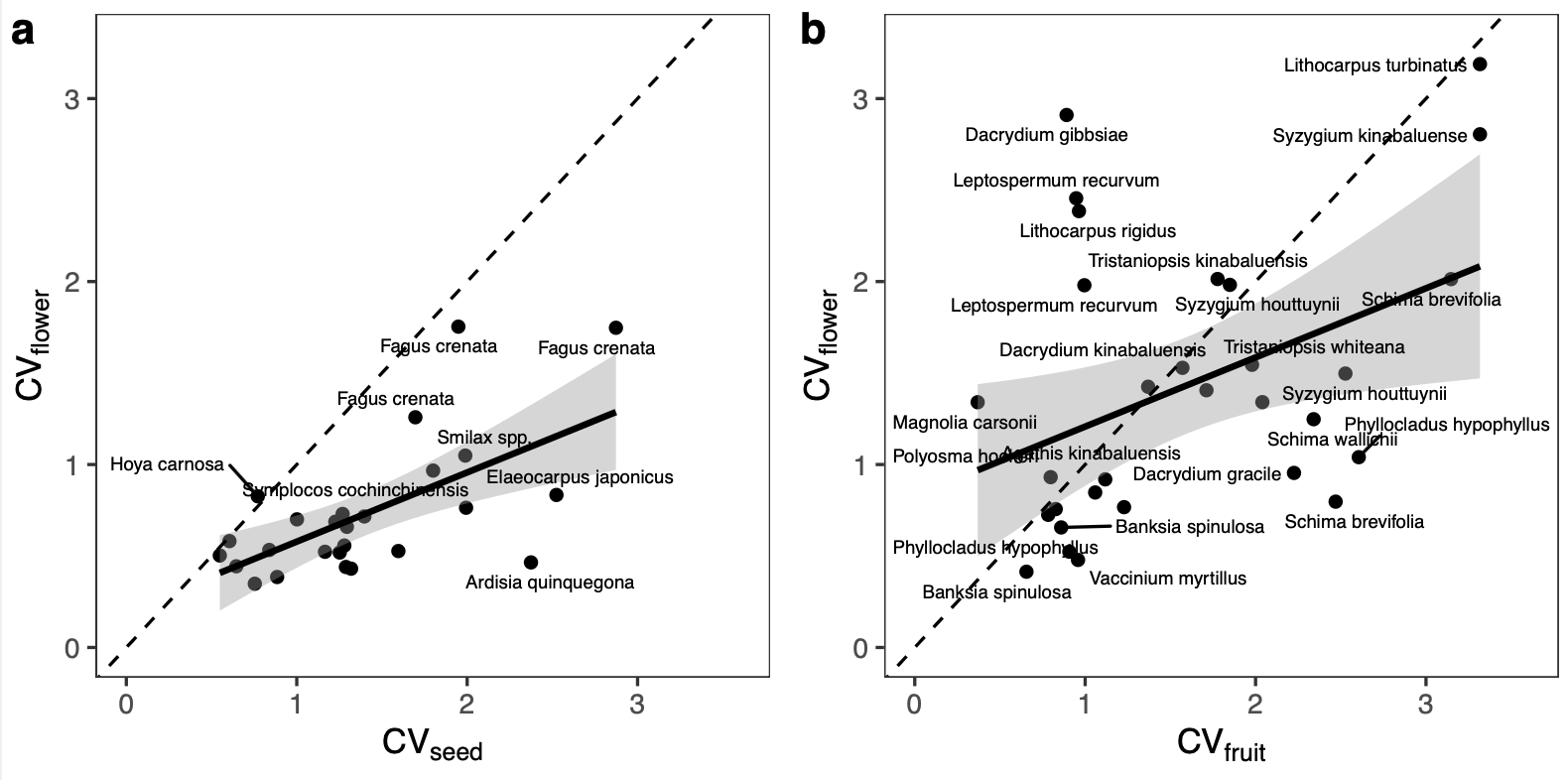

*Figure S1.* The coefficients of variation of reproduction (CVp = standard deviation/mean) within single populations are positively correlated across both (a) flowers and seeds and (b) flowers and fruits. Dashed lines indicate the 1:1 line. Solid lines and grey ribbons indicate regression lines and 95% confidence intervals. A subset of species names are labelled. Species names may appear multiple times for species that had multiple representative populations in MASTREE+.

SUPPORTING INFORMATION III

Supplementary Tables & Figures

**Table S1**. Summary statistics of model parameters in range shift velocity models. Range edge and temperature shift velocities are presented in kilometres/year for latitudinal edge shifts and metres/year for elevational edge shifts.

| Parameter | Min | Max | Mean | SD |
| --- | --- | --- | --- | --- |
| *Leading latitudinal edge shifts* | | | | |
| CVp | 0.37 | 2.8 | 1.25 | 0.40 |
| Range shift velocity | –1.21 | 1.13 | –0.091 | 0.38 |
| Temperature shift velocity | 0.040 | 2.54 | 1.34 | 1.01 |
| *Leading elevational edge shifts* | | | | |
| CVp | 0.35 | 2.08 | 1.15 | 0.43 |
| Range shift velocity | –3.60 | 12.88 | 1.90 | 3.49 |
| Temperature shift velocity | 0.35 | 7.29 | 4.64 | 1.41 |
| *Trailing latitudinal edge shifts* | | | | |
| CVp | 0.37 | 1.95 | 1.15 | 0.32 |
| Range shift velocity | –7.46 | 3.45 | –0.18 | 1.58 |
| Temperature shift velocity | 0.079 | 2.31 | 0.99 | 0.97 |
| *Trailing elevational edge shifts* | | | | |
| CVp | 0.35 | 2.08 | 1.15 | 0.41 |
| Range shift velocity | –13.13 | 6.06 | 0.025 | 3.24 |
| Temperature shift velocity | 2.19 | 8.12 | 4.27 | 1.71 |

**Table S2**. Summary statistics of model parameters in range size models. Latitudinal and elevational ranges are calculated as the difference between the 97.5th and 2.5th percentiles. CVp (coefficient of variation) values are calculated as the standard deviation/mean of time series of reproductive effort.

| Parameter | Min | Max | Mean | SD |
| --- | --- | --- | --- | --- |
| Alpha hull range sizes (million km^2^) | 0.00054 | 66.73 | 4.65 | 9.70 |
| Latitudinal range (degrees) | 0.073 | 99.29 | 18.38 | 15.48 |
| Elevational range (metres) | 0 | 6584 | 1286 | 704 |
| CVp | 0.024 | 3.61 | 1.17 | 0.57 |
| Median range latitude (degrees, absolute values) | 0.0081 | 61.21 | 18.26 | 16.97 |
| Median range elevation (metres) | 6.5 | 2868 | 527 | 464 |

**Table S3**. Families represented in the range size models (n = 688 species).

| Family | Count | Proportion |
| --- | --- | --- |
| Fabaceae | 54 | 7.85% |
| Fagaceae | 49 | 7.12% |
| Pinaceae | 49 | 7.12% |
| Sapindaceae | 34 | 4.94% |
| Myrtaceae | 29 | 4.22% |
| Rubiaceae | 27 | 3.92% |
| Bignoniaceae | 21 | 3.05% |
| Annonaceae | 19 | 2.76% |
| Malvaceae | 19 | 2.76% |
| Apocynaceae | 16 | 2.33% |
| Moraceae | 16 | 2.33% |
| Anacardiaceae | 14 | 2.03% |
| Betulaceae | 13 | 1.89% |
| Euphorbiaceae | 13 | 1.89% |
| Lauraceae | 13 | 1.89% |
| Poaceae | 13 | 1.89% |
| Clusiaceae | 10 | 1.45% |
| Malpighiaceae | 10 | 1.45% |
| Meliaceae | 10 | 1.45% |
| Primulaceae | 9 | 1.31% |
| Sapotaceae | 9 | 1.31% |
| Cannabaceae | 8 | 1.16% |
| Rosaceae | 8 | 1.16% |
| Rutaceae | 8 | 1.16% |
| Nothofagaceae | 7 | 1.02% |
| Burseraceae | 6 | 0.87% |
| Cupressaceae | 6 | 0.87% |
| Ebenaceae | 6 | 0.87% |
| Ericaceae | 6 | 0.87% |
| Myristicaceae | 6 | 0.87% |
| Oleaceae | 6 | 0.87% |
| Phyllanthaceae | 6 | 0.87% |
| Arecaceae | 5 | 0.73% |
| Dilleniaceae | 5 | 0.73% |
| Dipterocarpaceae | 5 | 0.73% |
| Melastomataceae | 5 | 0.73% |
| Podocarpaceae | 5 | 0.73% |
| Salicaceae | 5 | 0.73% |
| Urticaceae | 5 | 0.73% |
| Araliaceae | 4 | 0.58% |
| Calophyllaceae | 4 | 0.58% |
| Chrysobalanaceae | 4 | 0.58% |
| Combretaceae | 4 | 0.58% |
| Elaeocarpaceae | 4 | 0.58% |
| Juglandaceae | 4 | 0.58% |
| Polygonaceae | 4 | 0.58% |
| Araucariaceae | 3 | 0.44% |
| Cordiaceae | 3 | 0.44% |
| Erythropalaceae | 3 | 0.44% |
| Hypericaceae | 3 | 0.44% |
| Irvingiaceae | 3 | 0.44% |
| Lamiaceae | 3 | 0.44% |
| Magnoliaceae | 3 | 0.44% |
| Menispermaceae | 3 | 0.44% |
| Pentaphylacaceae | 3 | 0.44% |
| Proteaceae | 3 | 0.44% |
| Theaceae | 3 | 0.44% |
| Acanthaceae | 2 | 0.29% |
| Achariaceae | 2 | 0.29% |
| Asphodelaceae | 2 | 0.29% |
| Celastraceae | 2 | 0.29% |
| Cornaceae | 2 | 0.29% |
| Erythroxylaceae | 2 | 0.29% |
| Lecythidaceae | 2 | 0.29% |
| Loganiaceae | 2 | 0.29% |
| Nyctaginaceae | 2 | 0.29% |
| Pandaceae | 2 | 0.29% |
| Passifloraceae | 2 | 0.29% |
| Solanaceae | 2 | 0.29% |
| Strombosiaceae | 2 | 0.29% |
| Symplocaceae | 2 | 0.29% |
| Violaceae | 2 | 0.29% |
| Vitaceae | 2 | 0.29% |
| Aextoxicaceae | 1 | 0.15% |
| Amaryllidaceae | 1 | 0.15% |
| Aphloiaceae | 1 | 0.15% |
| Aptandraceae | 1 | 0.15% |
| Aquifoliaceae | 1 | 0.15% |
| Araceae | 1 | 0.15% |
| Aristolochiaceae | 1 | 0.15% |
| Atherospermataceae | 1 | 0.15% |
| Cardiopteridaceae | 1 | 0.15% |
| Cercidiphyllaceae | 1 | 0.15% |
| Comandraceae | 1 | 0.15% |
| Connaraceae | 1 | 0.15% |
| Convolvulaceae | 1 | 0.15% |
| Cunoniaceae | 1 | 0.15% |
| Cyperaceae | 1 | 0.15% |
| Elaeagnaceae | 1 | 0.15% |
| Flacourtiaceae | 1 | 0.15% |
| Gesneriaceae | 1 | 0.15% |
| Gnetaceae | 1 | 0.15% |
| Huaceae | 1 | 0.15% |
| Humiriaceae | 1 | 0.15% |
| Lacistemataceae | 1 | 0.15% |
| Lythraceae | 1 | 0.15% |
| Ochnaceae | 1 | 0.15% |
| Phyllocladaceae | 1 | 0.15% |
| Polygalaceae | 1 | 0.15% |
| Putranjivaceae | 1 | 0.15% |
| Ranunculaceae | 1 | 0.15% |
| Rhizophoraceae | 1 | 0.15% |
| Sabiaceae | 1 | 0.15% |
| Simaroubaceae | 1 | 0.15% |
| Smilacaceae | 1 | 0.15% |
| Staphyleaceae | 1 | 0.15% |
| Stilbaceae | 1 | 0.15% |
| Styracaceae | 1 | 0.15% |
| Ulmaceae | 1 | 0.15% |
| Verbenaceae | 1 | 0.15% |
| Viburnaceae | 1 | 0.15% |
| Vochysiaceae | 1 | 0.15% |
| Winteraceae | 1 | 0.15% |

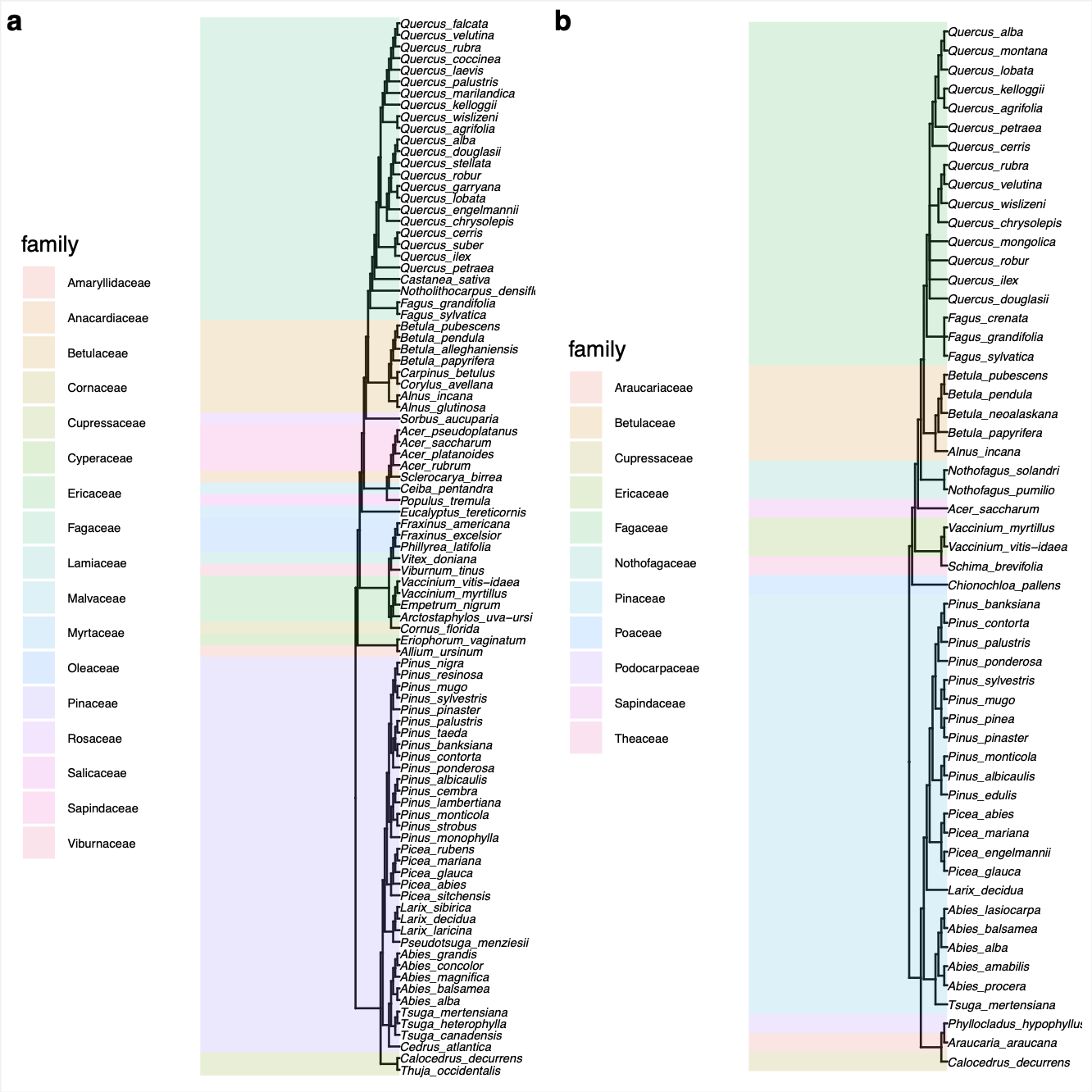
*Figure S2.* Phylogenetic relationships between species used to analyze (a) the effect of masting variability (CV = standard deviation/mean) on climate tracking and (b) the effect of range position on CV (Fig. 3, Table 3). Colours represent separate families.

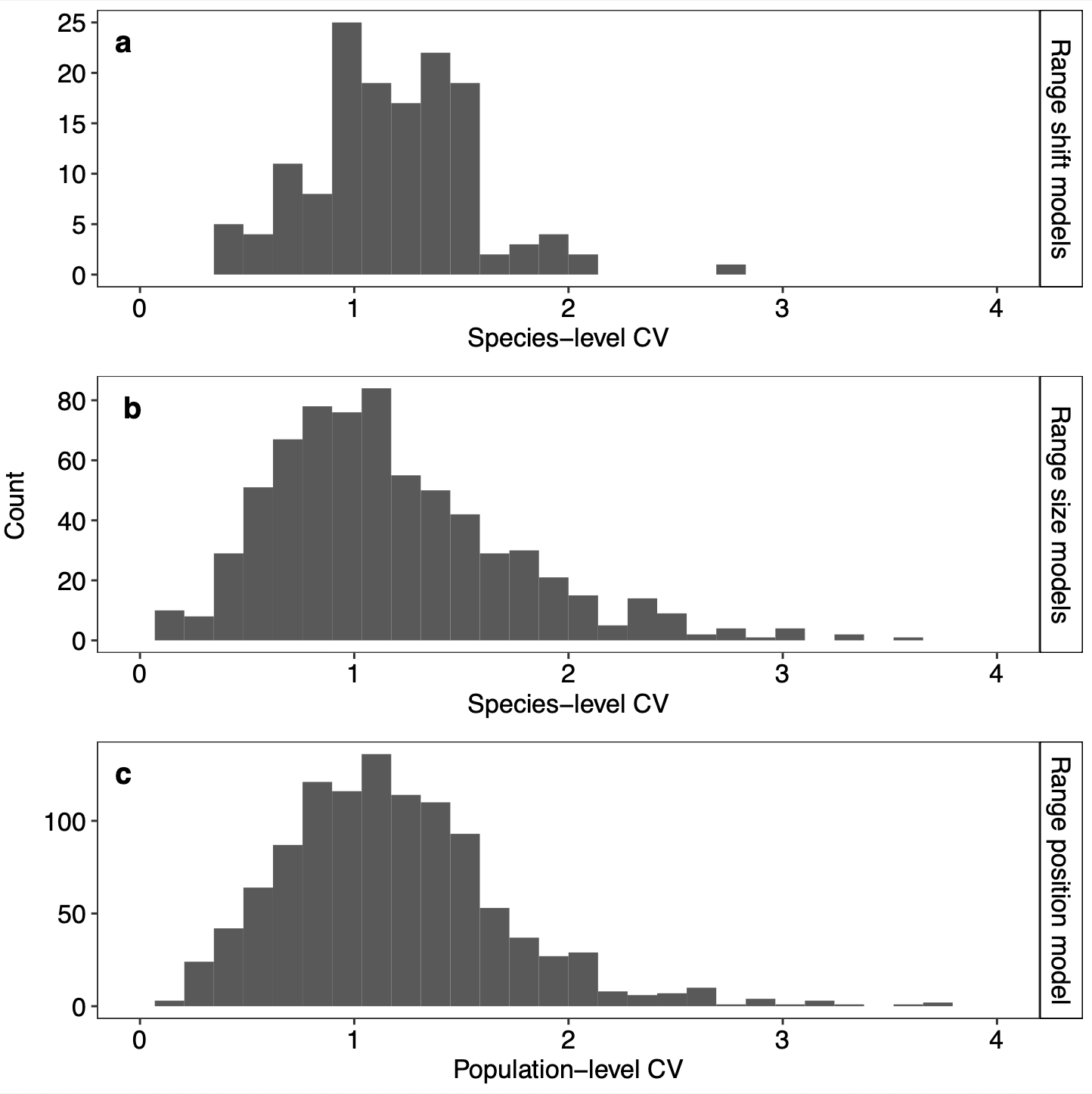
*Figure S3*. Species-level and population-level coefficients of variation (CVp) calculated from MASTREE+ data (Hacket-Pain *et al.* 2022) used in (a) range shift models (Table 1, Fig. 1), (b) range size models (Table 2, Fig. 2), and (c) the range position model (Table 3, Fig. 3).

SUPPORTING INFORMATION REFERENCES

Burgman, M.A. & Fox, J.C. (2003). Bias in species range estimates from minimum convex polygons: implications for conservation and options for improved planning. *Animal Conservation forum*, 6, 19–28.

Chamberlain, S., Barve, V., Mcglinn, D., Oldoni, D., Desmet, P., Geffert, L., *et al.* (2025). rgbif: Interface to the Global Biodiversity Information Facility API.

Davis Rabosky, A., Cox, C., Rabosky, D., Title, P., Holmes, I., Feldman, A., *et al.* (2016). Coral snakes predict the evolution of mimicry across New World snakes. *Nature Communications*.

GBIF.org. (2025). Occurrence Download. https://doi.org/10.15468/dl.enkmj2

Hacket-Pain, A., Foest, J.J., Pearse, I.S., LaMontagne, J.M., Koenig, W.D., Vacchiano, G., *et al.* (2022). MASTREE+: Time-series of plant reproductive effort from six continents. *Glob. Chang. Biol.*, 28, 3066–3082.

Hollister, J., Shah, T., Nowosad, J., Robitaille, A.L., Beck, M.W. & Johnson, M. (2025). elevatr: Access Elevation Data from Various APIs.

Lenoir, J., Bertrand, R., Comte, L., Bourgeaud, L., Hattab, T., Murienne, J., *et al.* (2020). Species better track climate warming in the oceans than on land. *Nat. Ecol. Evol.*, 4, 1044–1059.

Posit team. (2025). RStudio: Integrated Development Environment for R.

R Core Team. (2025). R: A Language and Environment for Statistical Computing.

Zizka, A., Silvestro, D., Andermann, T., Azevedo, J., Duarte Ritter, C., Edler, D., *et al.* (2019). CoordinateCleaner: Standardized cleaning of occurrence records from biological collection databases. *Methods Ecol. Evol.*, 10, 744–751.
